# Inferred gut microbial network topology does not improve infection prediction beyond species richness in Gambian toddlers

**DOI:** 10.64898/2026.12.02.770947

**Authors:** Ogochukwu N. Ofordile

## Abstract

Interaction networks have been proposed to explain why diverse gut communities resist infection, but the idea has rarely been tested against species richness, the simplest alternative. We asked whether features of an inferred species-association network predict infection beyond richness in 452 Gambian toddlers from the IHAT-GUT trial, using 16S rRNA gene profiles from days 1, 15 and 85 and dated infection records. We framed the question as four operational criteria of a distributed adaptive system (history-dependent state, state-dependent response, anticipatory buffering and self-repair) and examined those that three timepoints allow. In cross-validated models, network features did not improve infection prediction over richness (change in area under the curve −0.015 to +0.010). Edge density, mean degree and module evenness were strongly collinear with richness (R^2^ 0.47–0.50 at day 85; richness variance inflation factor 12.5), but hub fraction and hub-removal robustness were nearly independent of it (R^2^ ≤ 0.04) and were also uninformative, as were network features orthogonalized to richness, and the result was unchanged with two other network estimators. Networks did not differ between never-ill and ill children, composition showed no distinct states or hysteresis, and *Prevotella stercorea* was not a network hub. Most of the compositional difference between never-ill and ill children was attributable to richness. These exploratory, low-power results do not refute an interaction-topology account, but they show where it would have to outperform richness and define the longitudinal and perturbation data needed to test it.

**Importance:** Gut microbiome richness falls with industrialization, and one proposed consequence is reduced resistance to infection. Whether resistance depends on how many taxa are present or on how they are connected is unresolved, and negative results that bear on the question are rarely reported. We analyzed a well-characterized cohort of Gambian toddlers with dated infections and found that a standard inferred association network added no predictive information beyond richness, and that apparent signatures of alternative states or history dependence were attributable to richness. The study is exploratory and cannot test dynamic properties, but it sets out measurable criteria, shows which can and cannot be examined with three timepoints, and provides open code and data so that better-powered longitudinal or perturbation studies can be compared directly with these estimates.

## Introduction

The ecological insurance hypothesis proposes that species-rich communities buffer disturbance because different species perform overlapping functions, so that loss of one does not eliminate a function (1). Applied to the gut, it predicts that richer and more redundant communities should resist infection and recover from perturbation (2). This question matters for global health because microbiome richness falls with industrialization (3), but redundancy has proved difficult to measure. Gene-content similarity can be incorporated into similarity-sensitive diversity measures (4), yet functional redundancy depends on the function and the ecological scale examined (5).

In a companion analysis of 452 Gambian toddlers with dated infections, species richness was lower in children who had been ill, and higher richness preceded fewer subsequent infections. Gene-content redundancy was almost collinear with richness (Spearman ρ = 0.93 at diversity order q = 0), and its additional contribution did not survive multiplicity correction (6). The same cohort has linked one species, Prevotella stercorea, to protection against infection independently of richness (7, 8).

These findings leave open an alternative interpretation: protection may depend less on how many taxa or shared genes a community contains than on how its members are connected. A community could retain resilience through interaction structure even when conventional measures of redundancy add little to richness. Here we state that possibility as four operational criteria, ask whether network features predict infection beyond richness in a cohort with dated infections, and report which criteria the available data can and cannot address.

### Conceptual framework

We propose treating the gut microbiome as a distributed adaptive system. Taxa are nodes, interactions such as competition, cross-feeding and antagonism are edges, and the host immune system provides a slowly varying coupling that shapes which configurations persist (Fig. 1a). Community states are patterns of node activity to which the network tends to return after perturbation. Collective properties such as colonization resistance can therefore emerge from the structure of connections rather than from any single node.

**Figure 1.**
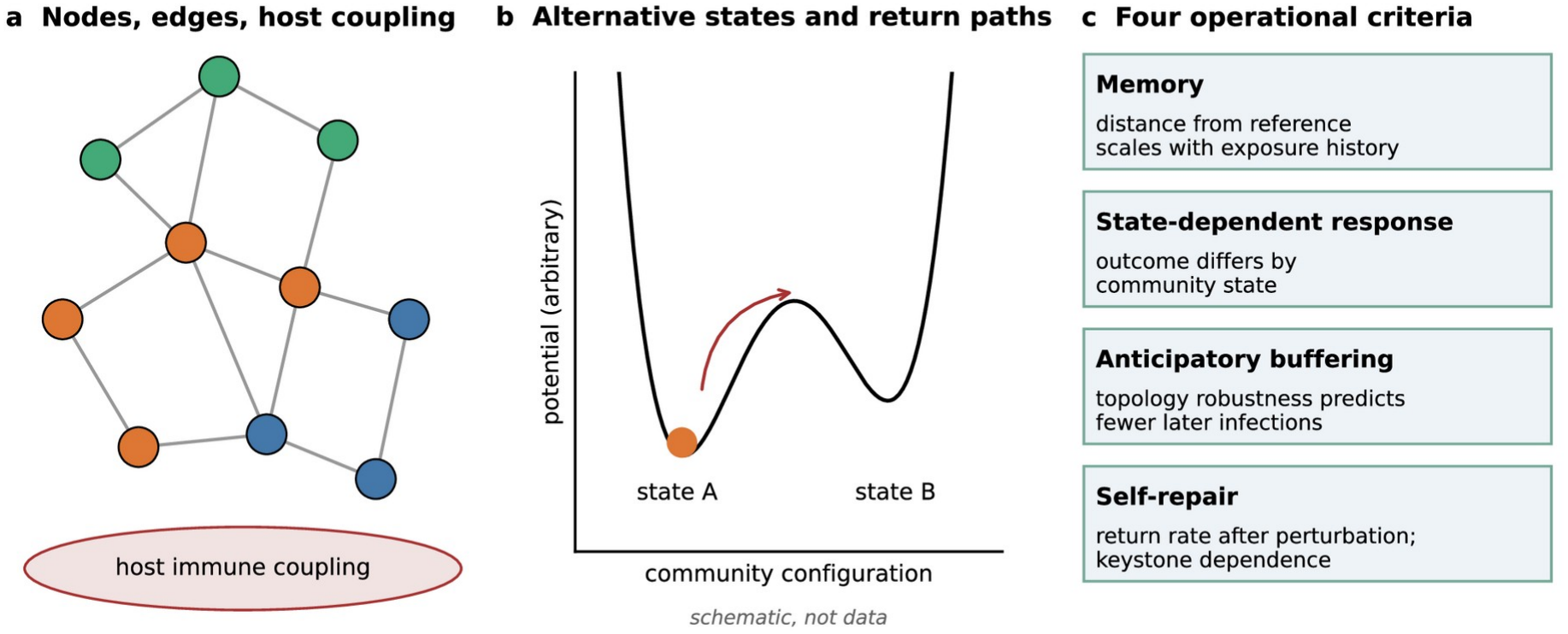
Conceptual model and operational criteria. (a) Taxa as nodes, interactions as edges, and host immune coupling. (b) Schematic of alternative community states and a return path; the curve is illustrative and not derived from data. (c) The four criteria tested in Table 1.

The analogy to artificial networks is mathematical. Hopfield-type recurrent networks hold multiple stable states and recover them from partial cues (9), and generalized Lotka–Volterra communities are formally related, with stability set by the number, strength and arrangement of interactions (10). Studies of the gut have reported alternative community states and recovery trajectories associated with interaction heterogeneity and strongly interacting species (11–13) (Fig. 1b). Stability theory also shows that interaction structure and higher-order interactions can alter persistence and coexistence (14, 15). The basal-cognition literature applies the vocabulary of memory and decision to non-neural systems (16). We borrow that vocabulary only as a prompt for measurement and make no claim about experience, integrated information or agency.

**TABLE 1.** Operational criteria for a distributed adaptive-system model of the gut microbiome, with the corresponding result in IHAT-GUT.

| **Criterion** | **Operational definition** | **Prediction beyond richness** | **Minimum data** | **Falsifier** | **IHAT-GUT result** |
|---|---|---|---|---|---|
| Memory | History-dependent return state after perturbation | Distance from reference state rises with prior exposure burden at fixed richness | Baseline plus repeated sampling after documented exposures | No relation after richness adjustment | No association after richness adjustment (burden p = 0.79; recency p = 0.99); weak test with three timepoints |
| State-dependent response | Discrete or multimodal community states with different outcomes | Same perturbation, different outcome by state; states predict outcome beyond richness | Hundreds of baseline samples plus perturbation outcomes | Unimodal composition; state adds nothing to richness | No evidence (PC1 unimodal; states track richness; post-day-85 infection 11.9% vs 11.6%) |
| Anticipatory buffering | Interaction topology that degrades slowly under node loss | Topology robustness predicts fewer later infections and beats degree-preserving nulls | Pre-outcome baseline sample and measured or inferred network | Cross-validated AUC gain of zero or less | No gain over richness (AUC change −0.015 to +0.010); network features partly collinear with richness (Supplementary Table S8) |
| Self-repair | Return rate to baseline; dependence on specific nodes | Return rate relates to topology; knock-out of a keystone node slows return | Dense time series; node knock-out | Return rate unrelated to topology; no knock-out effect | Not testable with three timepoints; P. stercorea not a hub |

Two cautions define the scope. First, ordinary stability theory may already explain every property listed below, so the model is useful only where it predicts what richness and pairwise-interaction theory do not. Second, we do not assume that the host and its microbiota form a unit of selection, a position that remains debated (17); host immunity is treated as a coupled environment. Colonization resistance (18) and microbiota-directed immune calibration (19) provide the mechanistic basis for including immunity in the system.

Redundancy in this framework is the presence of parallel routes through which a function or barrier can be maintained. A community of many genomes with similar gene content could remain fragile if they share a critical dependency, whereas a smaller community could be robust if its interactions provide parallel routes. Gene-content similarity alone cannot distinguish these configurations (5), which would explain why it tracks richness and adds little.

### Four operational criteria

We formulated four operational criteria, each tied to a measurable prediction and a falsifier (Fig. 1c; Table 1). The cohort can address only some of them.

The four criteria correspond to distinct properties. Memory is a history-dependent community state: after perturbation, communities should settle into configurations that depend on prior exposure, so that at fixed richness distance from a reference state increases with exposure history. State-dependent response requires distinct, multimodal community states in which the same perturbation produces different outcomes and which predict outcome beyond richness. Anticipatory buffering is a structural property: communities whose networks degrade more slowly under simulated node loss should experience fewer later infections than richness predicts and should outperform degree-preserving random networks. Self-repair is the return of a community towards its baseline after perturbation, at a rate that should depend on network structure and, potentially, on specific nodes; early-warning indicators of critical transitions (20) and empirical dynamic modeling (21) are the natural tools for the dynamic criteria once sampling is dense.

## Results

Of the 633 children in IHAT-GUT, 452 had day-85 profiles and outcomes: 137 had never been ill, 295 had an infection on or before day 85, and 20 had a first infection after day 85 (Materials and Methods).

Topology did not improve infection prediction beyond richness (Fig. 2b; Table 2; Supplementary Table S3). Changes in cross-validated area under the curve (AUC) relative to the richness model were −0.015 (95% CI −0.025 to −0.006) for day-1 samples (340 of 516 children later infected), 0.010 (−0.019 to 0.043) for day 15, 0.007 (−0.017 to 0.030) for illness history at day 85, and −0.004 (−0.018 to 0.010) for infections after day 85 (53 events). Absolute AUC ranged from 0.57 to 0.69, and ten compositional principal components did not improve prediction. Day-15 network density showed a nominal association with infection (odds ratio [OR] 0.66 per SD, p = 0.012, q = 0.058), and day-85 hub-removal robustness a nominal association opposite in direction to the model (OR 1.30, p = 0.027, q = 0.13); neither survived correction (Supplementary Table S4). At day 85, the observed network’s AUC was borderline against degree-preserving random networks (empirical p 0.05–0.10 across reruns), but its gain over richness was indistinguishable from zero. The result did not depend on the network estimator: with SparCC or neighbourhood-selection networks of the same edge count, changes in AUC relative to the richness model ranged from −0.022 to 0.000 (upper 95% limits ≤ 0.023), and a denser SparCC network gave −0.018 to −0.007 (Supplementary Table S9).

**TABLE 2.** Summary of tests in the IHAT-GUT cohort. Values are changes in cross-validated AUC relative to the richness model unless stated; all analyses are exploratory.

| **Test** | **Data (n)** | **Key result** |
|---|---|---|
| Prediction from day-1 sample, any infection | 516 children, 340 events | AUC change vs richness −0.015 (−0.025, −0.006) |
| Prediction from day-15 sample, any infection | 408, 285 | +0.010 (−0.019, 0.043) |
| Day-85 sample, ever ill (retrospective) | 452, 315 | +0.007 (−0.017, 0.030) |
| Day-85 sample, infection after day 85 | 452, 53 | −0.004 (−0.018, 0.010) |
| Overlap of network features with richness (day 85) | 452 | R<sup>2</sup> 0.47–0.50 (edge density, mean degree, module evenness); ≤ 0.04 (hub fraction, robustness; any timepoint) |
| Never-ill vs ill network structure | 137 vs 137 (size-matched) | Permutation p = 0.40–0.60 (0.22–0.54 richness-matched) |
| Community states and multimodality | 452 | PC1 dip p = 0.20; two states differ by richness; no difference in later infection (p = 1.0) |
| Within-child stability, never-ill vs ill | 244–361 pairs | p = 0.42–0.92 |
| Hysteresis (burden; recency) | 295 children with prior infection | p = 0.79; p = 0.99 |
| Composition, never-ill vs ill (PERMANOVA) | 452 | F = 2.86, p = 0.004; after richness residualization F = 1.25, p = 0.092 |
| P. stercorea as hub | 224 taxa | Degree 2 (53rd percentile); betweenness 0; abundance OR 0.92 (0.73, 1.16) |
| Information beyond richness (all 224 taxa, ridge; interaction vs additive boosting) | 516, 340 (day 1) | +0.009 (−0.004 to 0.023) bits; interaction −0.002 (−0.006 to 0.001) bits |

**Figure 2.**
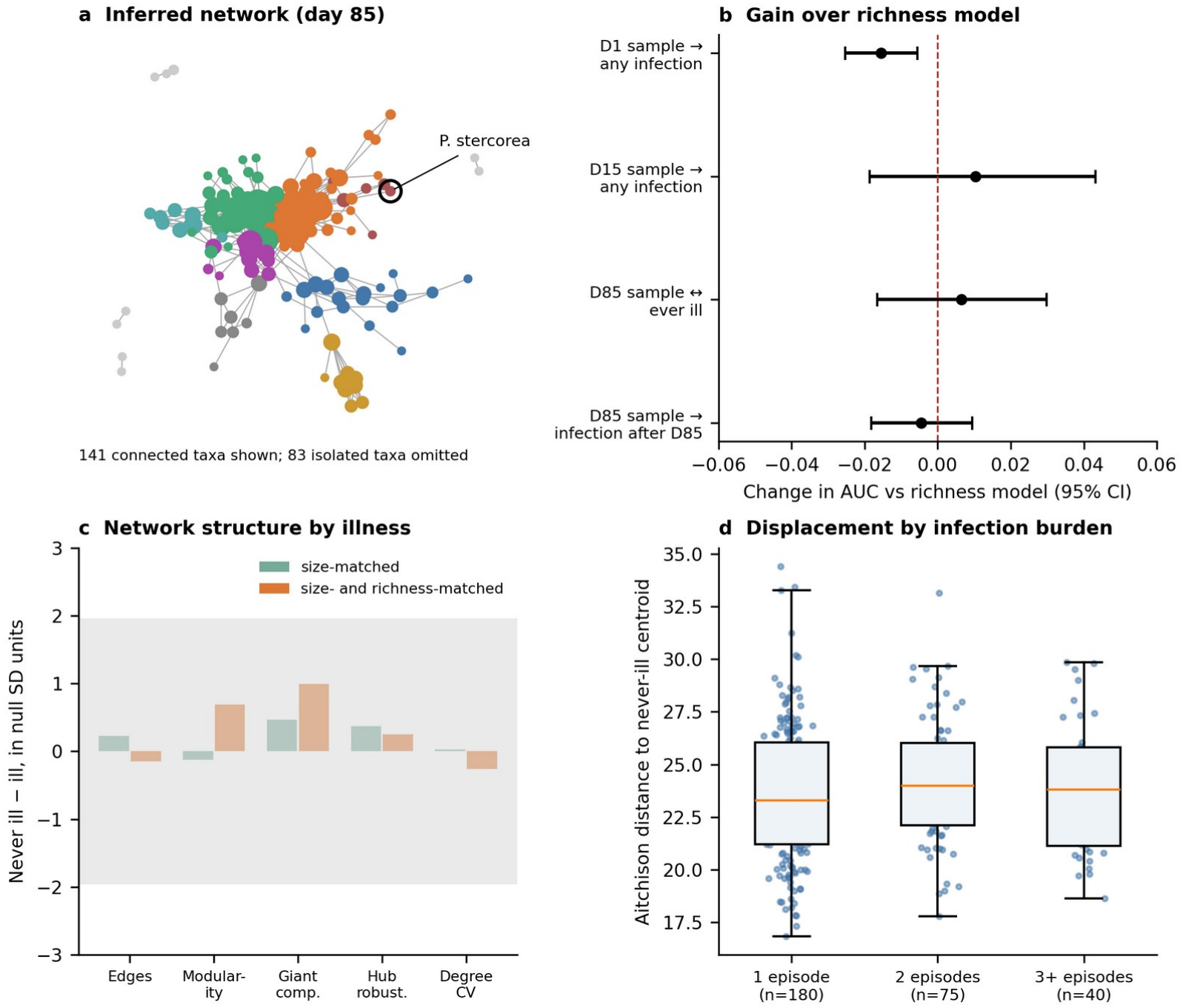
First test in the IHAT-GUT cohort. (a) Network inferred at day 85 (graphical lasso on centered log-ratio data; 141 connected taxa shown, 83 isolated taxa omitted); node size indicates degree, colors indicate modules of five or more taxa, and the ring marks P. stercorea. (b) Change in cross-validated AUC when network features are added to a model containing covariates and richness, by sample timepoint and outcome (bootstrap 95% CI). (c) Differences in network metrics between never-ill and ill children, in units of the label-permutation null SD; the grey band marks ±1.96. (d) Aitchison distance of day-85 samples from the never-ill centroid by number of infection episodes before day 85.

### Overlap of network features with richness

Edge density, mean degree and module evenness were strongly correlated with richness (day 85: Spearman ρ = −0.69, 0.70 and 0.67; R^2^ = 0.47, 0.50 and 0.48), whereas hub fraction and hub-removal robustness, the basis of the anticipatory-buffering criterion, were almost independent of it (R^2^ ≤ 0.04 at every timepoint; Supplementary Table S8). Together the five features explained 0.92 of the variance in richness, and the variance inflation factor for richness in a model containing covariates and all five features was 12.5 at day 85 (12.4–12.9 across timepoints; at most 8.9 for a network feature), so individual coefficients were not interpreted and prediction was assessed by cross-validation. In degree-preserving rewired networks, the dependence of mean degree (R^2^ = 0.61) and module evenness (R^2^ = 0.48) on richness was as strong as observed, so it arises largely from computing features on the sub-network of taxa present in each child; the dependence of edge density was not reproduced (R^2^ = 0.02) and reflects the arrangement of edges in the observed network. Features orthogonalized to richness, its square and the covariates were equally uninformative: changes in AUC relative to the richness model were −0.017 (day 1), +0.010 (day 15) and +0.008 (day 85, ever ill), compared with −0.016, +0.007 and +0.005 for the unadjusted features in the same calculation (point estimates).

Network structure also did not differ between never-ill and ill children. Edges, modularity, giant-component size, hub-removal robustness and degree heterogeneity were similar in permutation tests (p = 0.40–0.60), including after richness matching (p = 0.22–0.54) (Fig. 2c; Supplementary Table S5).

Composition provided no evidence of distinct states or memory (Supplementary Table S6). The first principal component was unimodal (dip test p = 0.20). The best two-state solution separated communities primarily by richness (76 versus 111 species) and had modest separation (silhouette 0.27). The low-richness state contained more ever-ill children (78% versus 64%, p = 0.001), but subsequent infection did not differ between states (11.9% versus 11.6%, p = 1.0). Within-child distances between timepoints were 69–82% of between-child distances and did not differ between never-ill and ill children (p = 0.42–0.92). Among children with prior infection, neither episode count (p = 0.79) nor time since the last episode (p = 0.99) predicted distance from the never-ill centroid after adjustment for richness and covariates (Fig. 2d; unadjusted estimates in Supplementary Table S1). Never-ill and ill children differed in overall composition (PERMANOVA pseudo-F = 2.86, p = 0.004), but after residualizing on richness and covariates the difference was no longer statistically supported (F = 1.25, p = 0.092).

P. stercorea was not a network hub. It had two edges, to Paraprevotella xylaniphila and Prevotella ruminicola, present in 85% and 75% of bootstrap networks, respectively. Its degree was at the 53rd percentile, its betweenness was zero, and its removal disconnected one node. Neither its abundance (OR 0.92 per SD, 95% CI 0.73–1.16) nor the mean abundance of its network neighbors (OR 0.85, 95% CI 0.66–1.09) predicted infection after adjustment for richness (Supplementary Table S7).

### Information in the full community beyond richness

Adding all 224 taxa to the richness model did not improve held-out log-loss for day-1 samples (+0.009 bits per child, 95% CI −0.004 to 0.023; Supplementary Table S2), day-15 samples (+0.010, −0.008 to 0.027) or infection after day 85 (−0.011, −0.034 to 0.013). Interaction-capable boosting did not outperform additive boosting at day 1 (−0.002, −0.006 to 0.001) or after day 85 (−0.003, −0.009 to 0.002) and performed slightly worse at day 15 (−0.004, −0.008 to −0.0002). Additive boosting itself performed close to chance (AUC 0.51–0.57), so this analysis cannot detect small interaction effects.

## Discussion

In these data, interaction-network features carried no predictive information about infection beyond richness, whether tested forward from day-1 profiles, against the full community, or after removing the part of topology that overlaps with richness. The day-85 analyses likewise found no evidence that illness history produced distinct states, hysteresis or a hub-based architecture, and most of the compositional difference between never-ill and ill children was attributable to richness. Predictive performance was modest throughout, and richness itself added little to a covariate-only model.

These findings do not establish that interaction topology is biologically irrelevant. The cohort has three sampling timepoints, 137 never-ill children and a sparse inferred network (density 1.8%). The upper confidence limits for the gain in AUC over richness were 0.043 or lower in every analysis, so the data are compatible with small gains but not with large ones; formal power was not calculated, and smaller effects cannot be excluded. Of 315 ever-ill children, 295 had been infected before the day-85 sample, so day-85 associations may reflect consequence as well as susceptibility, and three timepoints cannot test recovery or self-repair. The null for network structure also does not show that redundancy resides in gene content, since that measure was near-null once richness was considered. Overlap with richness does not explain the null, because the features least related to richness, including hub-removal robustness, were equally uninformative.

A main limitation is that the network is inferred from cross-sectional abundance data, which captures statistical association and not ecological dependence (22). The null did not depend on the estimator (SparCC, neighbourhood selection; Supplementary Table S9), but all three infer association from the same data and share this limitation. Genome-scale metabolic models of the member taxa offer one route to dependencies that do not rest on co-occurrence: reconstructions are available for several hundred gut taxa (23) and can be used to predict cross-feeding and competition between pairs of taxa. A network built on predicted metabolic interactions could then be tested against richness in the same way as the association network here. This requires genomes or well-matched reference genomes for the taxa, which 16S rRNA gene profiles provide only partly, so shotgun metagenomes or isolates would be needed. We have not carried out this analysis, and metabolic networks have their own assumptions, including medium composition and the absence of host and regulatory effects.

### Implications for interventions

The distinction between richness and topology has practical implications. Within this framework, the association of *P. stercorea* with lower infection risk is unlikely to be explained by centrality in the inferred abundance network. If protection depends on parallel routes through an interaction network, adding species counts alone may be insufficient, and adding taxa that connect otherwise separate modules could have different effects; if it instead depends on a host-facing species, a single-strain intervention could be sufficient. In the inferred network, 83 of the 224 taxa analyzed were isolated, so these alternatives are empirically distinguishable in future experiments. The present analysis establishes neither mechanism: if the association reflects a protective effect, host-facing mechanisms or other properties of the organism should be tested directly rather than inferred from network position.

### Data needed to test the hypothesis

A decisive test of the distributed-system hypothesis requires three components that the present cohort lacks. First, dense longitudinal sampling around natural or experimental perturbations would allow recovery rates, hysteresis and early-warning indicators to be measured (20, 21). Second, perturbations of known origin, including antibiotic exposure, enteric challenge or targeted depletion, would separate history-dependent recovery from continuing exposure. Third, measured interactions, defined consortia or gnotobiotic knock-outs of candidate nodes would test whether specific nodes and interaction structures causally determine resilience. Comparing industrialized and non-industrialized cohorts would then address the broader ecological question of whether the loss of richness associated with industrialization also represents loss of topological redundancy.

The model should face a straightforward standard. If topology repeatedly fails to predict resilience beyond richness in better-powered longitudinal and perturbation studies, the distributed-system hypothesis should be abandoned. If it predicts recovery or resistance where richness does not, it would provide evidence for a form of ecological organization that richness alone cannot capture.

## Conclusion

We stated the idea of the gut microbiome as a distributed adaptive system as four operational criteria and applied those that a cohort with dated infections and three sampling timepoints permits. Network topology added no predictive information to richness, and the predicted signatures of adaptive organization, distinct states, hysteresis and hub-based structure, were not observed. These exploratory, low-power results do not refute the hypothesis. They constrain it by showing where it must outperform richness, and they define the longitudinal and perturbation data needed to test it.

## Materials and Methods

### Cohort and data

IHAT-GUT (NCT02941081) was a double-blind, placebo-controlled trial of an iron supplement in 633 children aged 6–35 months in the Upper River Region of The Gambia (2017–2018). We used 16S rRNA gene profiles from stool collected on days 1, 15 and 85 together with dated adverse events. Infection was defined as any adverse event classified as infection (acute respiratory infection, diarrhea or fever). Analyses used the 452 children with day-85 profiles and outcomes (Results). Species-level counts for 488 taxa were used for composition; network analyses used the 224 taxa present in at least 10% of day-85 samples.

### Network inference

Counts were centered log-ratio transformed with a pseudocount of 0.5 (24). A sparse conditional-dependence network was estimated with the graphical lasso (25), with the penalty selected by extended Bayesian information criterion (26), and modules were identified with the Louvain algorithm (27). The network contained 440 edges (83% positive) and 12 modules of two or more taxa. It is an inferred association network, not a measured interaction map, as expected for compositional, cross-sectional data (22). For each child, topology features were calculated on the sub-network of species present: density, mean degree, hub fraction, module evenness, and robustness of the largest connected component to targeted hub removal. The day-85 network was estimated without outcome information and applied to day-1 and day-15 samples. To test whether the result depended on the estimator, the day-85 network was also inferred with SparCC (28), using the median of 20 Dirichlet resamples, and with neighbourhood selection (29), using lasso with the union rule, each thresholded to the 440 edges of the graphical-lasso network, and with SparCC at 880 edges; all downstream steps were unchanged (Supplementary Table S9).

### Statistical tests

Infection prediction was assessed by repeated (30 times) five-fold cross-validated logistic regression, using models containing covariates (age, sex, height-for-age z score, trial arm, season, village and sequencing depth), richness, network features, and ten compositional principal components. Network features were benchmarked against 20 degree-preserving randomized networks. We compared networks from never-ill and size-matched ill children, with and without richness matching, using 60 label permutations. We tested multimodality (dip test), two-state clustering, within-child stability, and hysteresis, defined as the relationship between distance from the never-ill centroid and infection burden or time since the last episode, with adjustment for richness and covariates. Overall composition was compared by PERMANOVA (499 permutations), with and without residualizing on richness and covariates. Bootstrap networks (60 resamples) assessed edge stability. The q values are Benjamini–Hochberg adjusted within each analysis across the five topology features. All analyses are exploratory and were not pre-registered.

### Overlap of network features with richness

Each network feature was regressed on standardized richness (linear and quadratic terms, with and without covariates), and R^2^ and Spearman correlations were calculated at each timepoint. Variance inflation factors were calculated in the model containing covariates, richness and all five features, and the same regressions were repeated for 20 degree-preserving rewired networks. To test whether the part of topology unrelated to richness carried signal, the five features were residualized on richness, its square and the covariates, and cross-validated AUC was compared between the richness model and models that added the raw or the residualized features.

### Information beyond richness

To ask whether any part of the community, and not only network topology, carried information about infection beyond richness, we compared the covariate-and-richness model with models that added all 224 taxa (ridge logistic regression, penalty chosen by nested cross-validation) and with gradient-boosted trees restricted to depth 1 (additive) or depth 2 (pairwise interactions), using the same repeated cross-validation. Performance was measured as the reduction in held-out log-loss relative to a prevalence-only model (bits per child), and differences are given with 95% bootstrap intervals over children (Supplementary Methods). Both this analysis and the overlap analysis were added after the main results were known.

## Software and Reproducibility

Analyses were run in Python 3.13.18 with numpy 2.5.3, pandas 3.0.5, scipy 1.18.1, scikit-learn 1.9.1, statsmodels 0.15.0, networkx 3.7, diptest 0.12.0, pyreadr 0.5.9 and matplotlib 3.11.2. Cross-validation, permutation and bootstrap procedures used fixed random seeds. Input checksums were recorded, and an independent script compared regenerated values with those reported in this manuscript (25 of 25 checks passed in a clean run).

## Acknowledgments

We thank the children, families, and clinic and field teams of the IHAT-GUT trial.

## Statements and Declarations

### Ethics approval

IHAT-GUT (ClinicalTrials.gov NCT02941081) was approved by the Gambia Government/MRC Joint Ethics Committee (SCC1489) and under Clinical Trials Authorisation HP373/347/16/MJK(80). This analysis used existing trial data.

### Consent to participate

Written informed consent was obtained from parents or guardians of all participating children.

### Consent for publication

Not applicable.

### Data availability

Analysis input files (merged microbiome–host table and adverse events) are available from Mendeley Data (doi:10.17632/fr5p4cgc7j.2); the R1-only amplicon sequence variant table is available from Mendeley Data (https://data.mendeley.com/datasets/rb4wd2z7sp/1); raw 16S rRNA gene reads are available from the European Nucleotide Archive (ERP110905).

### Code availability

Code for the network, prediction, state, hysteresis, keystone, information, overlap and estimator-sensitivity analyses, with fixed seeds and a script that checks regenerated values against those reported here, is available in the reproducibility package SI_repro (https://github.com/ofordile-star/western-microbiome-fragility) and will be archived at Zenodo with a DOI upon acceptance.

### Author contributions

O.N.O.: Conceptualization, Methodology, Software, Validation, Formal analysis, Investigation, Data curation, Visualization, Writing – original draft, Writing – review & editing, Project administration.

