## Supplementary Information for "Inferred gut microbial network topology does not improve infection prediction beyond species richness in Gambian toddlers"

*Ofordile ON*

#### Supplementary Methods: information beyond richness

The analysis used the data, covariates and repeated (30 times) stratified five-fold cross-validation of the main analysis (Materials and Methods); the day-85 forward analysis also included prior infection count and infection in the 14 days before sampling. Information was the reduction in held-out log-loss relative to a prevalence-only model, in bits per child (a lower bound on the mutual information between model output and outcome). Differences between models are child-level means over repeats with 95% percentile bootstrap intervals (2000 resamples of children).

Four models were compared. The reference model was logistic regression on covariates and richness, as in the main analysis. The additive taxa model was ridge logistic regression adding all 224 taxa, with the penalty chosen by nested three-fold cross-validation and covariates and richness weighted ten-fold so that the penalty acted mainly on the taxa. Additive and interaction-capable models were gradient-boosted trees of depth 1 (stumps, strictly additive) and depth 2 (pairwise interactions) on the same features, with fixed settings (learning rate 0.03, minimum leaf size 20, L2 regularization 1.0, up to 300 iterations with internal early stopping) that were not tuned. Interaction effects were assessed only by comparing depth 2 with depth 1 within the same learner family. The day-85 forward analysis had 53 events and has very low power for these contrasts.

Because additive boosting performed close to chance, these analyses cannot detect small interaction effects and do not show that none exist. Code is 18_information_baselines.py in the reproducibility package.

#### Supplementary Methods: network-estimator sensitivity

To test whether the main result depended on the graphical lasso, the day-85 network over the same 224 taxa was also inferred with SparCC (ref. 28) and with Meinshausen–Bühlmann neighbourhood selection (ref. 29). SparCC was computed on the 488-taxon count table (20 Dirichlet resamples, median correlation, up to 10 exclusion iterations at a threshold of 0.1) and restricted to the 224 taxa; the 440 strongest edges by absolute correlation were retained, and in a further analysis the 880 strongest. For neighbourhood selection, each centered log-ratio transformed taxon was regressed on all others by lasso, an edge was drawn if either coefficient was non-zero, and the penalty was chosen so that the network had 440 edges, the edge count of the graphical-lasso network. Modules (Louvain), per-child features, the comparison with the richness model, repeated cross-validation, degree-preserving null networks (20, with 8 repeats each) and bootstrap intervals were as in the main analysis. The graphical-lasso rows reproduce the main analysis to within resampling error; AUC changes and empirical null p values differ slightly from Supplementary Table S3 because the rewired networks and bootstrap samples are redrawn. The edge sets overlapped only partly with the graphical-lasso network (Jaccard index 0.45 for SparCC at 440 edges, 0.60 for neighbourhood selection and 0.34 for SparCC at 880 edges). Code is alt_networks.py in the reproducibility package.

#### Supplementary Table S1. Hysteresis models with and without adjustment for richness

*Linear models among the 295 children with infection before day 85. The outcome is the standardized Aitchison distance from the never-ill centroid; coefficients are in SD of distance per unit of the term. All models adjust for age, sex, height-for-age z score, trial arm, season, village and sequencing depth; adjusted models also include standardized richness. Table 1 and Table 2 report the richness-adjusted p values.*

| Term | Coefficient (no richness) | p | Coefficient (richness-adjusted) | p |
| --- | --- | --- | --- | --- |
| Infection burden (per episode, capped at 4) | 0.033 | 0.67 | 0.021 | 0.79 |
| Days since last episode (per day) | 0.0006 | 0.81 | 0.00003 | 0.99 |

### Supplementary Table S2. Information about infection beyond richness

*Panel A: cross-validated performance. Information is held-out log-loss reduction versus a prevalence-only model (bits per child). Panel B: differences with 95% bootstrap intervals (positive = more information in the second model). All analyses exploratory.*

#### A. Model performance

| Analysis | Model | AUC | Information (bits/child) |
| --- | --- | --- | --- |
| Day-1 sample → any infection (n = 516, 340 events) | Reference: covariates + richness | 0.584 | 0.0067 |
| Day-1 sample → any infection (n = 516, 340 events) | + 224 taxa, additive ridge | 0.589 | 0.0154 |
| Day-1 sample → any infection (n = 516, 340 events) | + 224 taxa, boosting depth 1 (additive) | 0.507 | −0.0034 |
| Day-1 sample → any infection (n = 516, 340 events) | + 224 taxa, boosting depth 2 (interactions) | 0.515 | −0.0057 |
| Day-15 sample → any infection (n = 408, 285) | Reference: covariates + richness | 0.600 | 0.0078 |
| Day-15 sample → any infection (n = 408, 285) | + 224 taxa, additive ridge | 0.608 | 0.0174 |
| Day-15 sample → any infection (n = 408, 285) | + 224 taxa, boosting depth 1 (additive) | 0.546 | 0.0000 |
| Day-15 sample → any infection (n = 408, 285) | + 224 taxa, boosting depth 2 (interactions) | 0.539 | −0.0039 |
| Day-85 sample → infection after day 85 (n = 452, 53) | Reference: covariates + richness | 0.692 | 0.0362 |
| Day-85 sample → infection after day 85 (n = 452, 53) | + 224 taxa, additive ridge | 0.673 | 0.0253 |
| Day-85 sample → infection after day 85 (n = 452, 53) | + 224 taxa, boosting depth 1 (additive) | 0.571 | 0.0024 |
| Day-85 sample → infection after day 85 (n = 452, 53) | + 224 taxa, boosting depth 2 (interactions) | 0.562 | −0.0010 |

#### B. Contrasts

| Analysis | Contrast | Difference (bits/child) | 95% CI |
| --- | --- | --- | --- |
| Day-1 sample → any infection (n = 516, 340 events) | Taxa beyond richness (ridge vs reference) | +0.009 | −0.004 to 0.023 |
| Day-1 sample → any infection (n = 516, 340 events) | Interaction vs additive (boosting depth 2 vs depth 1) | −0.002 | −0.006 to 0.001 |
| Day-15 sample → any infection (n = 408, 285) | Taxa beyond richness (ridge vs reference) | +0.010 | −0.008 to 0.027 |
| Day-15 sample → any infection (n = 408, 285) | Interaction vs additive (boosting depth 2 vs depth 1) | −0.004 | −0.008 to −0.0002 |
| Day-85 sample → infection after day 85 (n = 452, 53) | Taxa beyond richness (ridge vs reference) | −0.011 | −0.034 to 0.013 |
| Day-85 sample → infection after day 85 (n = 452, 53) | Interaction vs additive (boosting depth 2 vs depth 1) | −0.003 | −0.009 to 0.002 |

### Supplementary Table S3. Cross-validated infection prediction: all models

Area under the receiver operating characteristic curve (AUC) from repeated (30 times) five-fold cross-validated logistic regression. Covariates were age, sex, height-for-age z score, trial arm, season, village and sequencing depth (the day-85 forward analysis also included prior infection count and infection in the 14 days before sampling). Change in AUC is relative to the covariates + richness model, with 95% bootstrap intervals (1,000 resamples). Network features: edge density, mean degree, hub fraction, module evenness and hub-removal robustness of the sub-network of taxa present in each child. Empirical null p values change slightly between reruns because the rewired networks are redrawn.

| Analysis | Model | AUC | Change in AUC vs richness model (95% CI) |
| --- | --- | --- | --- |
| Day-1 sample → any infection (n = 516, 340 events) | Covariates only | 0.583 | −0.002 (−0.016 to 0.012) |
| Day-1 sample → any infection (n = 516, 340 events) | Covariates + richness (reference) | 0.584 | reference |
| Day-1 sample → any infection (n = 516, 340 events) | Covariates + Hill numbers (q = 0, 1, 2) | 0.580 | −0.005 (−0.022 to 0.012) |
| Day-1 sample → any infection (n = 516, 340 events) | Covariates + network features | 0.569 | −0.014 (−0.026 to −0.003) |
| Day-1 sample → any infection (n = 516, 340 events) | Covariates + richness + network features | 0.568 | −0.015 (−0.025 to −0.006) |
| Day-1 sample → any infection (n = 516, 340 events) | Covariates + richness + 10 CLR principal components | 0.562 | −0.022 (−0.053 to 0.006) |
| Day-1 sample → any infection (n = 516, 340 events) | Covariates + richness + rewired-network features (mean of 20 degree-preserving nulls) | 0.572 | empirical p for observed ≥ null = 0.81 |
| Day-15 sample → any infection (n = 408, 285 events) | Covariates only | 0.599 | +0.0003 (−0.015 to 0.015) |
| Day-15 sample → any infection (n = 408, 285 events) | Covariates + richness (reference) | 0.600 | reference |
| Day-15 sample → any infection (n = 408, 285 events) | Covariates + Hill numbers (q = 0, 1, 2) | 0.594 | −0.006 (−0.020 to 0.008) |
| Day-15 sample → any infection (n = 408, 285 events) | Covariates + network features | 0.604 | +0.005 (−0.026 to 0.037) |
| Day-15 sample → any infection (n = 408, 285 events) | Covariates + richness + network features | 0.607 | +0.010 (−0.019 to 0.043) |
| Day-15 sample → any infection (n = 408, 285 events) | Covariates + richness + 10 CLR principal components | 0.583 | −0.014 (−0.047 to 0.017) |
| Day-15 sample → any infection (n = 408, 285 events) | Covariates + richness + rewired-network features (mean of 20 degree-preserving nulls) | 0.592 | empirical p for observed ≥ null = 0.10 |
| Day-85 sample ↔ ever ill (n = 452, 315 events; retrospective) | Covariates only | 0.605 | −0.015 (−0.042 to 0.012) |
| Day-85 sample ↔ ever ill (n = 452, 315 events; retrospective) | Covariates + richness (reference) | 0.621 | reference |
| Day-85 sample ↔ ever ill (n = 452, 315 events; retrospective) | Covariates + Hill numbers (q = 0, 1, 2) | 0.623 | +0.003 (−0.019 to 0.024) |
| Day-85 sample ↔ ever ill (n = 452, 315 events; retrospective) | Covariates + network features | 0.616 | −0.002 (−0.024 to 0.022) |
| Day-85 sample ↔ ever ill (n = 452, 315 events; retrospective) | Covariates + richness + network features | 0.626 | +0.007 (−0.017 to 0.030) |
| Day-85 sample ↔ ever ill (n = 452, 315 events; retrospective) | Covariates + richness + 10 CLR principal components | 0.615 | −0.003 (−0.038 to 0.031) |
| Day-85 sample ↔ ever ill (n = 452, 315 events; retrospective) | Covariates + richness + rewired-network features (mean of 20 degree-preserving nulls) | 0.615 | empirical p for observed ≥ null = 0.05 |

| | | | |
|---|---|---|---|
| Day-85 sample → infection after day 85 (n = 452, 53 events) | Covariates only | 0.688 | −0.005 (−0.026 to 0.016) |
| Day-85 sample → infection after day 85 (n = 452, 53 events) | Covariates + richness (reference) | 0.692 | reference |
| Day-85 sample → infection after day 85 (n = 452, 53 events) | Covariates + Hill numbers (q = 0, 1, 2) | 0.697 | +0.006 (−0.010 to 0.022) |
| Day-85 sample → infection after day 85 (n = 452, 53 events) | Covariates + network features | 0.681 | −0.009 (−0.024 to 0.006) |
| Day-85 sample → infection after day 85 (n = 452, 53 events) | Covariates + richness + network features | 0.685 | −0.004 (−0.018 to 0.010) |
| Day-85 sample → infection after day 85 (n = 452, 53 events) | Covariates + richness + 10 CLR principal components | 0.669 | −0.022 (−0.048 to 0.003) |
| Day-85 sample → infection after day 85 (n = 452, 53 events) | Covariates + richness + rewired-network features (mean of 20 degree-preserving nulls) | 0.681 | empirical p for observed ≥ null = 0.48 |

#### Supplementary Table S4. Individual network features and infection, adjusted for richness

Odds ratios per standard deviation from logistic regression of infection on one standardized network feature added to the covariates + richness model. The q values are Benjamini–Hochberg adjusted within each analysis across the five features.

| Analysis | Feature | Odds ratio per SD (95% CI) | p | q |
|---|---|---|---|---|
| Day-1 sample → any infection (n = 516, 340 events) | Edge density | 0.93 (0.72–1.21) | 0.61 | 0.93 |
| Day-1 sample → any infection (n = 516, 340 events) | Mean degree | 0.96 (0.73–1.27) | 0.79 | 0.93 |
| Day-1 sample → any infection (n = 516, 340 events) | Hub fraction | 0.95 (0.78–1.16) | 0.64 | 0.93 |
| Day-1 sample → any infection (n = 516, 340 events) | Module evenness | 0.98 (0.74–1.30) | 0.90 | 0.93 |
| Day-1 sample → any infection (n = 516, 340 events) | Hub-removal robustness | 1.01 (0.83–1.23) | 0.93 | 0.93 |
| Day-15 sample → any infection (n = 408, 285 events) | Edge density | 0.66 (0.48–0.91) | 0.01 | 0.06 |
| Day-15 sample → any infection (n = 408, 285 events) | Mean degree | 0.85 (0.60–1.19) | 0.35 | 0.44 |
| Day-15 sample → any infection (n = 408, 285 events) | Hub fraction | 0.82 (0.65–1.05) | 0.11 | 0.19 |
| Day-15 sample → any infection (n = 408, 285 events) | Module evenness | 1.11 (0.79–1.55) | 0.56 | 0.56 |
| Day-15 sample → any infection (n = 408, 285 events) | Hub-removal robustness | 0.79 (0.62–1.01) | 0.06 | 0.15 |
| Day-85 sample ↔ ever ill (n = 452, 315 events; retrospective) | Edge density | 1.13 (0.83–1.54) | 0.43 | 0.53 |
| Day-85 sample ↔ ever ill (n = 452, 315 events; retrospective) | Mean degree | 1.25 (0.92–1.69) | 0.16 | 0.26 |
| Day-85 sample ↔ ever ill (n = 452, 315 events; retrospective) | Hub fraction | 1.18 (0.94–1.47) | 0.15 | 0.26 |
| Day-85 sample ↔ ever ill (n = 452, 315 events; retrospective) | Module evenness | 1.04 (0.77–1.40) | 0.79 | 0.79 |
| Day-85 sample ↔ ever ill (n = 452, 315 events; retrospective) | Hub-removal robustness | 1.30 (1.03–1.64) | 0.03 | 0.13 |
| Day-85 sample → infection after day 85 (n = 452, 53 events) | Edge density | 0.99 (0.65–1.49) | 0.95 | 0.95 |
| Day-85 sample → infection after day 85 (n = 452, 53 events) | Mean degree | 1.08 (0.70–1.68) | 0.72 | 0.90 |

| | | | | |
|---|---|---|---|---|
| Day-85 sample → infection after day 85 (n = 452, 53 events) | Hub fraction | 0.88 (0.65–1.20) | 0.41 | 0.90 |
| Day-85 sample → infection after day 85 (n = 452, 53 events) | Module evenness | 0.87 (0.56–1.36) | 0.54 | 0.90 |
| Day-85 sample → infection after day 85 (n = 452, 53 events) | Hub-removal robustness | 1.18 (0.86–1.62) | 0.32 | 0.90 |

#### Supplementary Table S5. Network structure in never-ill and ill children

Networks were re-estimated (graphical lasso, penalty fixed at the day-85 value) in the 137 never-ill children and in ill children, either as the mean of 15 random size-matched subsamples or as a single richness-matched subsample (each never-ill child matched to the ill child with the closest richness). Permutation p values use 60 random splits of all 452 children. Giant-component size is the fraction of the 224 taxa in the largest connected component; hub-removal robustness is the mean, over removal of 0–50% of taxa in order of degree, of the largest connected component as a fraction of the taxa present.

| Metric | Never ill | Ill (size-matched, mean) | Difference | Perm. p | Ill (richness-matched) | Difference | Perm. p |
|---|---|---|---|---|---|---|---|
| Edges | 656 | 633 | 23 | 0.51 | 671 | -15 | 0.53 |
| Modularity (Louvain) | 0.503 | 0.507 | -0.005 | 0.57 | 0.477 | 0.026 | 0.32 |
| Giant-component fraction | 0.790 | 0.769 | 0.021 | 0.40 | 0.746 | 0.045 | 0.22 |
| Hub-removal robustness | 0.325 | 0.304 | 0.021 | 0.42 | 0.310 | 0.014 | 0.50 |
| Degree heterogeneity (CV) | 1.125 | 1.123 | 0.002 | 0.60 | 1.150 | -0.025 | 0.49 |

#### Supplementary Table S6. Community states, multimodality and within-child stability

Two-state k-means on the first ten principal components of the CLR-transformed day-85 composition (silhouette 0.27); states differ in ever-ill proportion (chi-squared $p = 0.0012$) but not in infection after day 85 ($p = 1.00$). The P. stercorea dip statistic most likely reflects zero inflation after the 0.5 pseudocount and is not interpreted as a distinct state.

##### A. Two-state solution

| State | n | Mean richness | Ever ill by day 85 | Infection after day 85 | Mean prior infections |
|---|---|---|---|---|---|
| State 0 | 185 | 76 | 78% | 11.9% | 1.19 |
| State 1 | 267 | 111 | 64% | 11.6% | 0.90 |

##### B. Hartigan dip tests of unimodality

| Variable | Dip statistic | p |
|---|---|---|
| First principal component of CLR composition | 0.021 | 0.20 |
| Second principal component | 0.011 | 0.99 |
| Prevotella copri abundance (CLR) | 0.011 | 0.99 |

| | | |
|---|---|---|
| Prevotella stercorea abundance (CLR) | 0.068 | <0.001 |
| Richness | 0.013 | 0.94 |

##### C. Within-child versus between-child Aitchison distance between timepoints

| Pair | Children | Within-child median | Between-child median | Ratio | Never ill, median | Ill, median | Mann–Whitney p |
|---|---|---|---|---|---|---|---|
| D1→D15 | 244 | 24.8 | 35.9 | 0.69 | 25.0 (n = 77) | 24.7 | 0.91 |
| D15→D85 | 296 | 28.5 | 35.2 | 0.81 | 27.8 (n = 85) | 28.6 | 0.42 |
| D1→D85 | 361 | 29.0 | 35.2 | 0.82 | 28.7 (n = 116) | 29.4 | 0.46 |

#### Supplementary Table S7. Network hubs and the position of Prevotella stercorea

Panel A lists the ten taxa with the highest degree in the day-85 network, with P. stercorea and P. copri for comparison (224 taxa; degree percentile is the rank among all 224). Taxon labels omit the numeric suffix of the reference database identifier. Prevalence-matched taxa (prevalence within ±10 points of P. stercorea; n = 20) had a median degree of 5 compared with 2 for P. stercorea. In 60 bootstrap networks, P. stercorea had a mean degree of 2.5 (95% interval 0–5); its most frequent edges were to Paraprevotella xylaniphila 85%, Prevotella ruminicola 75%, Bacteroides 35%. Panel B gives odds ratios from logistic regression adjusted for richness, sequencing depth and covariates (and prior infection count and recent infection for the forward outcome).

##### A. Highest-degree taxa

| Taxon | Degree | Betweenness | Prevalence | Degree percentile |
|---|---|---|---|---|
| Ruminococcaceae UCG-002 | 40 | 0.151 | 77% | 100 |
| Bifidobacterium | 34 | 0.061 | 73% | 100 |
| Pseudobutyrivibrio ruminis | 24 | 0.019 | 77% | 99 |
| Eubacterium hallii | 23 | 0.024 | 75% | 99 |
| Eubacterium coprostanoligenes | 20 | 0.009 | 58% | 98 |
| Streptococcus lactarius | 19 | 0.036 | 21% | 97 |
| Catabacter hongkongensis | 19 | 0.018 | 41% | 97 |
| Clostridiales bacteriumA2-162 | 19 | 0.008 | 65% | 97 |
| Atopobium parvulum | 18 | 0.040 | 23% | 96 |
| Oscillibacter sp. | 18 | 0.020 | 79% | 96 |
| Prevotella stercorea | 2 | 0.000 | 88% | 53 |
| Prevotella copri | 2 | 0.000 | 100% | 53 |

##### B. P. stercorea abundance, neighbour abundance and infection

| Outcome | Model | Term | Odds ratio (95% CI) | p |
|---|---|---|---|---|
| Ever ill (day 85) | P. stercorea alone | P. stercorea abundance (CLR, per SD) | 0.92 (0.73–1.16) | 0.46 |
| Ever ill (day 85) | P. stercorea + neighbours | P. stercorea abundance (CLR, per SD) | 0.97 (0.76–1.24) | 0.80 |
| Ever ill (day 85) | P. stercorea + neighbours | Mean abundance of its network neighbours (CLR, per SD) | 0.85 (0.66–1.09) | 0.20 |
| Infection after day 85 | P. stercorea alone | P. stercorea abundance (CLR, per SD) | 0.86 (0.63–1.18) | 0.35 |
| Infection after day 85 | P. stercorea + neighbours | P. stercorea abundance (CLR, per SD) | 0.85 (0.60–1.20) | 0.36 |
| Infection after day 85 | P. stercorea + neighbours | Mean abundance of its network neighbours (CLR, per SD) | 1.04 (0.71–1.52) | 0.84 |

#### Supplementary Table S8. Overlap of network features with richness

Panel A: association of each per-child network feature with richness (n = 516, 408 and 452 children at days 1, 15 and 85). $R^2$ is from linear regression of the feature on standardized richness (linear), on richness and its square (quadratic), and on richness plus the covariates in Supplementary Table S3. The last column is the mean linear $R^2$ across 20 degree-preserving rewired networks applied to the same children. Panel B: joint overlap and prediction. Richness $R^2$ is the variance in richness explained by the five features together; variance inflation factors (VIF) are from the model containing covariates, richness and all five features; AUC is repeated cross-validated AUC for the richness model, with raw network features added, and with network features residualized on richness, its square and the covariates added (point estimates).

##### A. Each feature against richness

| Feature | Timepoint | Spearman $\rho$ | $R^2$ (linear) | $R^2$ (quadratic) | $R^2$ (+ covariates) | $R^2$ in rewired networks |
|---|---|---|---|---|---|---|
| Edge density | Day 1 | −0.69 | 0.45 | 0.46 | 0.46 | 0.02 |
| Edge density | Day 15 | −0.67 | 0.46 | 0.48 | 0.49 | 0.02 |
| Edge density | Day 85 | −0.69 | 0.47 | 0.47 | 0.48 | 0.02 |
| Mean degree | Day 1 | 0.75 | 0.54 | 0.58 | 0.55 | 0.66 |
| Mean degree | Day 15 | 0.74 | 0.56 | 0.60 | 0.57 | 0.68 |
| Mean degree | Day 85 | 0.70 | 0.50 | 0.56 | 0.52 | 0.61 |
| Hub fraction | Day 1 | 0.15 | 0.03 | 0.08 | 0.07 | 0.03 |
| Hub fraction | Day 15 | 0.13 | 0.04 | 0.07 | 0.08 | 0.04 |
| Hub fraction | Day 85 | 0.09 | 0.02 | 0.10 | 0.07 | 0.02 |
| Module evenness | Day 1 | 0.72 | 0.54 | 0.55 | 0.55 | 0.54 |
| Module evenness | Day 15 | 0.70 | 0.52 | 0.54 | 0.56 | 0.52 |

| | | | | | | |
|---|---|---|---|---|---|---|
| Module evenness | Day 85 | 0.67 | 0.48 | 0.49 | 0.50 | 0.48 |
| Hub-removal robustness | Day 1 | −0.10 | 0.01 | 0.02 | 0.08 | 0.37 |
| Hub-removal robustness | Day 15 | −0.04 | 0.00 | 0.02 | 0.14 | 0.41 |
| Hub-removal robustness | Day 85 | −0.09 | 0.01 | 0.02 | 0.08 | 0.33 |

##### B. Joint overlap and prediction

| Timepoint | n | Richness $R^2$ from five features | VIF, richness | Largest VIF, network feature | AUC, richness model | AUC, + network | AUC, + residualized network |
|---|---|---|---|---|---|---|---|
| Day 1 | 516 | 0.92 | 12.9 | 8.9 | 0.584 | 0.568 | 0.566 |
| Day 15 | 408 | 0.92 | 12.4 | 8.6 | 0.600 | 0.607 | 0.610 |
| Day 85 | 452 | 0.92 | 12.5 | 8.4 | 0.621 | 0.626 | 0.628 |

#### Supplementary Table S9. Network features added to the richness model under three network estimators

Change in repeated (30 times) five-fold cross-validated AUC versus the covariates + richness model, with 95% bootstrap intervals (1,000 resamples). Residualized: network features orthogonalized to richness, its square and the covariates. Null p: empirical p that the observed network gain is at least that of 20 degree-preserving rewired networks. The graphical-lasso rows reproduce the main analysis to within resampling error (rewired networks and bootstrap draws are redrawn). All networks have the same 224 taxa; edges and modules are given in brackets.

| Estimator (edges; modules) | Analysis | AUC, richness model | AUC, + network | Change in AUC (95% CI) | Change, residualized (95% CI) | Null p |
|---|---|---|---|---|---|---|
| Graphical lasso (main analysis) (440; 12) | D1 → any infection | 0.584 | 0.567 | -0.015 (-0.024 to -0.006) | -0.017 (-0.026 to -0.007) | 0.81 |
| Graphical lasso (main analysis) (440; 12) | D15 → any infection | 0.600 | 0.604 | +0.008 (-0.021 to +0.040) | +0.010 (-0.021 to +0.046) | 0.19 |
| Graphical lasso (main analysis) (440; 12) | D85 ↔ ever ill (retrospective) | 0.621 | 0.626 | +0.007 (-0.017 to +0.030) | +0.008 (-0.017 to +0.035) | 0.10 |
| Graphical lasso (main analysis) (440; 12) | D85 → infection after D85 | 0.692 | 0.684 | -0.006 (-0.020 to +0.008) | -0.003 (-0.019 to +0.013) | 0.29 |
| SparCC, 440 edges (440; 6) | D1 → any infection | 0.584 | 0.569 | -0.015 (-0.032 to -0.001) | -0.013 (-0.030 to +0.004) | 1.00 |
| SparCC, 440 edges (440; 6) | D15 → any infection | 0.600 | 0.593 | -0.004 (-0.028 to +0.017) | -0.005 (-0.029 to +0.017) | 0.52 |
| SparCC, 440 edges (440; 6) | D85 ↔ ever ill (retrospective) | 0.621 | 0.617 | -0.001 (-0.017 to +0.016) | -0.001 (-0.017 to +0.017) | 0.29 |
| SparCC, 440 edges (440; 6) | D85 → infection after D85 | 0.692 | 0.675 | -0.014 (-0.023 to -0.006) | -0.017 (-0.029 to -0.006) | 1.00 |
| Neighbourhood selection, 440 edges (440; 12) | D1 → any infection | 0.584 | 0.565 | -0.019 (-0.029 to -0.010) | -0.021 (-0.031 to -0.010) | 0.38 |

| | | | | | | |
|---|---|---|---|---|---|---|
| Neighbourhood selection, 440 edges (440; 12) | D15 → any infection | 0.600 | 0.598 | +0.000 (-0.023 to +0.023) | +0.006 (-0.024 to +0.034) | 0.29 |
| Neighbourhood selection, 440 edges (440; 12) | D85 ↔ ever ill (retrospective) | 0.621 | 0.614 | -0.005 (-0.023 to +0.011) | -0.004 (-0.027 to +0.016) | 0.52 |
| Neighbourhood selection, 440 edges (440; 12) | D85 → infection after D85 | 0.692 | 0.672 | -0.022 (-0.037 to -0.009) | -0.020 (-0.037 to -0.005) | 1.00 |
| SparCC, 880 edges (880; 6) | D1 → any infection | 0.584 | 0.570 | -0.014 (-0.028 to -0.000) | -0.013 (-0.031 to +0.003) | 1.00 |
| SparCC, 880 edges (880; 6) | D15 → any infection | 0.600 | 0.592 | -0.007 (-0.022 to +0.009) | +0.002 (-0.022 to +0.026) | 1.00 |
| SparCC, 880 edges (880; 6) | D85 ↔ ever ill (retrospective) | 0.621 | 0.610 | -0.008 (-0.021 to +0.004) | -0.008 (-0.023 to +0.008) | 1.00 |
| SparCC, 880 edges (880; 6) | D85 → infection after D85 | 0.692 | 0.675 | -0.018 (-0.034 to -0.003) | -0.016 (-0.036 to +0.004) | 1.00 |
